# *In Vivo* MicroCT Analysis Preceding the Onset of MRONJ Identifies Imaging Biomarkers of Disease Progression in Rice Rats with Localized Periodontitis

**DOI:** 10.64898/2026.12.24.776676

**Authors:** JI Aguirre, DG Freehill, D.K. Goodger, CM Castillo, CJ Cruz, B. Naranjo, C Conover, J Kura, JF Yarrow, DM Otzel, A Powers, A Gohel, DB Kimmel

## Abstract

Medication-related osteonecrosis of the jaw (MRONJ) is a debilitating condition occurring in patients receiving antiresorptives, such as zoledronic acid (ZOL), alongside concurrent oral risk factors like periodontitis (PD). MRONJ is classified into four clinical stages (0–3), with Stage 0 (prodrome) lacking exposed bone and presenting significant diagnostic challenges due to poorly defined radiographic features. Clinical oral exams and *in vivo* micro-CT scans were performed every 3 weeks during the temporal window preceding bone exposure to evaluate qualitative and quantitative radiographic features associated with the transition from the prodrome to overt disease. The histopathology analysis showed that MRONJ developed exclusively in PD/ZOL rats, with prevalences of bone exposure increasing progressively from 0% at 3 weeks to 67% by 12 weeks. Conversely, rats in the prodrome stage decreased from 100% at 3 weeks to 78%, 67%, and 33% at weeks 6, 9, and 12, respectively. Quantitative MicroCT analysis did not reveal significant longitudinal changes during the prodrome in PD/ZOL rats, thereby failing to distinguish between those remaining at Stage 0 and those progressing to overt disease. In contrast, qualitative assessment identified candidate early radiographic markers: cortical erosion was significantly more frequent in PD/ZOL rats that developed MRONJ three weeks before necropsy, whereas crater-like defects were more frequent at necropsy and increased longitudinally from baseline. Furthermore, a Composite Radiographic Index (CRI) showed a progressive increase in PD/ZOL rats that subsequently developed MRONJ, serving as a threshold indicator for disease onset. These findings support the diagnostic utility of advanced 3D imaging for identifying early radiographic changes before overt MRONJ is diagnosed.

**Highlights:**

- First sequential MicroCT characterization of the MRONJ prodrome in a rice rat model.
- Cortical erosion and crater-like defects predict onset weeks before bone exposure.
- Modified Composite Radiographic Index (CRI) tracks Stage 0 disease progression.
- Qualitative MicroCT data has higher diagnostic value for MRONJ than volume metrics
- Rats in Prodrome were 100%, 78%, 67%, and 33% at weeks 3, 6, 9, and 12, respectively.

## Introduction

Medication-related osteonecrosis of the jaw (MRONJ) is a potentially serious, debilitating condition defined as *exposed bone or bone that can be probed through a fistula(e) in the maxillofacial region, persisting for more than eight weeks in patients taking bone-modifying agents (BMAs) alone or combined with immune modulators or angiogenesis inhibitors, and with no history of radiation therapy or metastatic jaw disease* [1].

Current consensus indicates that MRONJ pathogenesis results from the synergy of systemic and local oral risk factors. Systemic risk factors involve the patient’s exposure to BMAs, such as the antiresorptive nitrogen-containing bisphosphonates (N-BPs; e.g., zoledronic acid [ZOL], alendronate [ALN]) or anti-RANKL antibodies (e.g., denosumab), which are used to manage bone metastases in patients with cancer [2–5] and to prevent fragility fractures in patients with osteoporosis [6]. Underlying inflammatory oral conditions, such as periodontal or periapical disease, extraction of compromised teeth, or mucosal trauma from ill-fitting removable dental prostheses, are usually cited as local oral risk factors for MRONJ [1, 7–19].

MRONJ in humans is classified into four stages based on clinical and radiographic severity, which do not necessarily progress in a linear, sequential manner [1]. *Stage 0* is characterized by intact mucosa, absence of exposed necrotic bone, and nonspecific clinical pain and radiographic findings in the jaw of patients taking BMAs. Once bone exposure or a fistula occurs, the disease is classified as *Stage* 1–3 based on specific clinical/radiographic features [1]. Stage 0 is a dynamic state; approximately 50% of Stage 0 patients eventually develop clinical bone exposure [20, 21].

We previously established a robust rice rat (*Oryzomys palustris*) model of MRONJ that recapitulates the clinical, radiographic, and histopathologic features of the human disease at Stages 1-3 [16, 19, 22].

In this model, ∼75% of rice rats with active, localized periodontitis (PD) treated with oncologic doses of ZOL developed clinical MRONJ with alveolar bone exposure after 12±4 weeks, while 100% of the rats progressed to MRONJ under these conditions by 18–24 weeks [19, 23–25]. The 12-week window following ZOL initiation, occurring before clinical bone exposure, provides a critical investigative timeframe for capturing pathogenic events during the prodromal phase of MRONJ (Stage 0), bridging the transition from the initiation of ZOL treatment (“*at-risk-patient*”) to the diagnosis of clinical MRONJ (Stages 1-3).

The 2022 AAOMS position paper reaffirmed radiographic evaluation as a cornerstone of MRONJ diagnosis [1]. Investigating this clinical application, Soundia *et al* [21] evaluated stage 0 MRONJ progression by analyzing five distinct radiographic features: trabecular sclerosis, cortical erosion, periosteal reaction, sequestration, and crater-like defects (**Figure 1A**). These parameters were also combined into a Composite Radiographic Index (CRI). The researchers demonstrated that patients who progressed from stage 0 to clinical bone exposure exhibited significantly higher CRI scores than those who remained stable or presented routine dental diseases. Notably, radiographic sequestration emerged as the strongest predictor of disease progression, appearing on initial cone-beam computed tomography (CBCT) scans in 90% of patients who ultimately developed bone exposure and remaining absent in 80% of those who did not progress [21].

**Figure 1.**
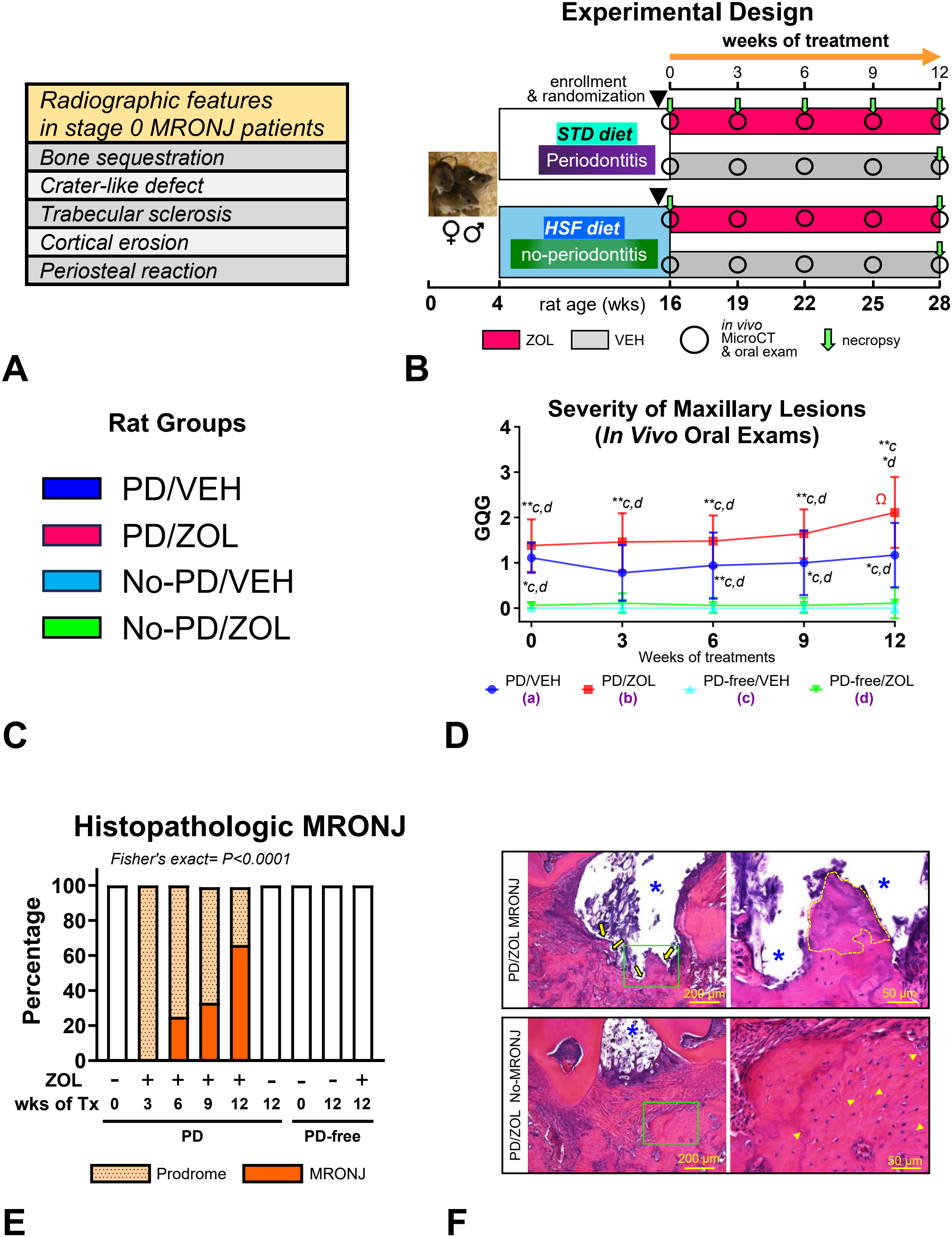
(**A**) Five radiographic features of stage 0 that predict the eventual occurrence of stages 1-3 MRONJ in human patients [21]. (**B**) Experimental design (longitudinal and cross-sectional approaches). For the longitudinal study, weaned 4-week-old male and female rice rats were randomized either to develop localized periodontitis (PD) by being fed a standard (STD) diet, or to be protected from PD by being fed a high soluble fiber (HSF) diet for 12 weeks. Rice rats with or without PD received either zoledronic acid (ZOL; 80 µg/kg q4 weeks; n = 45) or saline (n = 9). All rats underwent oral examinations, and their heads were scanned *in vivo* by MicroCT every 3 weeks for 12 weeks. For cross-sectional analysis, subgroups of ZOL-treated PD rats (n = 9 per time point) were euthanized at baseline, and at 3, 6, 9, and 12 weeks of treatment. PD rats injected with saline, and PD-free rats injected with either ZOL or saline, underwent the same assessments and were euthanized at baseline and after 12 weeks of treatment. **(C)** Experimental groups were PD/VEH (periodontitis; vehicle), PD/ZOL (periodontitis; ZOL), PD-free/VEH (no periodontitis; vehicle), and PD-free/ZOL (no periodontitis; ZOL). Corresponding color codes for each group are indicated. **(D)** *In vivo* longitudinal assessment of maxillary lesions was conducted via oral exams throughout the 12-week treatment period. Gross Quadrant Scores (GQGs) ranging from 0 to 4 were used to quantify lesion severity. Statistical analysis employed the Kruskal-Wallis nonparametric test, followed by Dunn’s multiple comparisons post hoc test. Significant differences were noted with *P values between 0.0072 and 0.034, and **P ≤ 0.0001. Groups were designated with different letters (a, b, c, d, e) accordingly. **(E)** Histopathologic examination of maxillae from rice rats with and without PD, treated with VEH or ZOL, revealed necrotic, exposed bone exclusively in PD/ZOL rats. The incidence of MRONJ in this group was 0% (0/9) at 3 weeks, 25% (2/8) at 6 weeks, 33% (3/9) at 9 weeks, and 67% (6/9) at 12 weeks. No MRONJ was observed in the PD/VEH, PD-free/VEH, or PD-free/ZOL groups. (**F**) Representative photomicrographs from PD/ZOL rats with MRONJ and from PD/ZOL rice rats without MRONJ, but with a GQG3 lesion. Maxillary oral lesions in the M2–M3 molar region are shown. In MRONJ lesions (upper panels), gingival epithelial ulceration exposes the underlying alveolar bone, with fragments of necrotic bone (yellow arrows) frequently associated with adherent bacterial colonies. The right image is a higher magnification of the boxed area in the left image (green rectangles), highlighting the exposed necrotic bone. The upper portion of the exposed alveolar bone, demarcated by a yellow dotted line, shows numerous contiguous empty osteocyte lacunae, in contrast to the deeper alveolar bone, where most lacunae contain osteocyte nuclei. In contrast, the lower panels show a PD/ZOL No-MRONJ rat (GQG3 lesion). A hyperplastic yet continuous gingival epithelium overlies the PDL and alveolar bone. The lower right image is a higher magnification of the boxed area in the lower left image (green rectangles) and shows alveolar bone in which most lacunae contain osteocyte nuclei; only a few empty osteocyte lacunae are present (yellow arrowheads). The blue asterisk indicates the oral cavity space, where food debris and hair shafts are sometimes observed impacted in the gingival epithelium. 4µm sections; H&E staining.

To further investigate these radiographic features during the prodromal phase of MRONJ, we established a systematic preclinical approach to identify imaging-based diagnostic features and characterize disease progression. Because the rice rat model accurately recapitulates these five key radiographic features at disease onset [25], longitudinal monitoring during the prodromal (Stage 0) window could provide a framework for discovering reliable predictive biomarkers for overt clinical disease and a potential target time frame for therapeutic intervention.

Thus, we conducted a longitudinal study using our established rice rat model to investigate qualitative and quantitative radiographic variables using *in vivo* microcomputed tomography (MicroCT) scans obtained throughout the prodromal phase of MRONJ.

We hypothesized that: (1) rats developing MRONJ will exhibit qualitative and quantitative MicroCT alterations during the prodromal phase; (2) specific radiographic features can serve as predictive indicators of MRONJ onset; and (3) alterations in the CRI will occur in ZOL-treated PD rats as lesions progress to MRONJ.

## Materials and Methods

### Animal Care and Management

Rice rats were bred in-house via a monogamous, continuous-breeding system [26]. At weaning (age 4 weeks), clinically healthy pups of both sexes with a body weight (BW) ≥ 30g and body condition score (BCS) ≥ 3.0 were selected and randomized. To minimize bias, littermates were distributed across experimental groups to balance sex and parental background [19]. Care and management followed the previously established protocols [19, 24, 25, 27]. Briefly, rice rats were housed by sex in groups of 2 to 5 per cage within individually ventilated cages (Allentown Nexgen 1800, Allentown, NJ) containing aspen shavings and microfilter tops. Rats had continuous access to irradiated reverse osmosis (RO) water via automated systems, supplemented with autoclaved RO water bottles as needed. The facility was maintained at 70–76°F with 30–70% humidity and a 12:12-hour light/dark cycle; breeder pairs were maintained under identical conditions but with a 14:10-hour cycle. Weekly cage maintenance included fresh bedding and enrichment items, such as red retreat shelters, wooden chew sticks, and sunflower seeds. All procedures were approved by the University of Florida Institutional Animal Care and Use Committee (IACUC) and the Malcom Randall VA Medical Center IACUC (for MicroCT imaging) and were conducted in AAALAC-accredited facilities.

### Study Design (Figure 1B)

We used 117 rice rats, with nearly equal numbers of males and females. Rats were randomized at weaning (4 weeks of age) to receive either a standard (STD) diet (Envigo Teklad LM-485 [irradiated 7912]) to cause the development of localized PD lesions or a high soluble fiber (HSF) diet (Research Diets Inc., Product #D15073101) to protect rice rats from developing localized PD lesions and remain PD-free, as previously described [19, 24, 25, 27].

To induce localized PD, 90 rice rats were enrolled to start receiving the STD diet at 4 weeks of age. This group size was determined based on historical data indicating that ∼60% of weaned rice rats fed the STD diet starting at 4 weeks of age develop localized PD lesions at the lingual aspect of the maxillary M2–M3 interdental region within 12 ± 2 weeks [22, 25, 27]. Following 12 weeks on the STD diet (∼16 weeks of age), *in vivo* oral exams revealed localized PD in 56 rats (27 males and 29 females). Lesions were identified and evaluated using established criteria for maxillary food impaction in this species [19, 22, 23, 28, 29]. Conversely, *in vivo* oral exams confirmed that all rats fed the HSF diet (n = 27) remained PD-free. Experimental groups were categorized by condition (PD vs. PD-free) and treatment (ZOL vs. VEH), yielding four groups: PD/VEH (n = 10; 5♂; 5♀), PD/ZOL (n = 46; 22♂; 24♀), PD-free/VEH (n = 9; 4♂; 5♀), and PD-free/ZOL (n = 9; 5♂; 4♀) (**Figure 1C**). Subgroups of rats with localized PD (n = 10; 5♂; 5♀) and those that were PD-free (n = 9; 5♂; 4♀) were euthanized at week 0 (∼16 weeks of age, after 12 weeks of STD vs HSF diet) to serve as baseline controls. The remaining rats that met the criteria for localized PD or PD-free status received either oncologic doses of ZOL (80 µg/kg; LKT Labs, St. Paul, MN, USA) or saline every 4 weeks for an additional 12 weeks [19, 24, 25, 27]. ZOL was dissolved in sterile saline (pH 7.2, 0.2 mg/mL) and administered via tail-vein injection (0.4 mL per 100 g BW).

To evaluate the MRONJ prodrome, the 46 PD/ZOL rats were randomized into subgroups and euthanized at 3, 6, 9, or 12 weeks of ZOL treatment (n=9–10/per time point). For specific variables, PD/ZOL rats were further stratified according to MRONJ status. Conversely, the remaining groups (PD/VEH, PD-free/VEH, and PD-free/ZOL), in which MRONJ never developed, were not subdivided and were euthanized exclusively at 12 weeks of VEH vs ZOL treatment (n=9–10/group).

All rats underwent *in vivo* MicroCT and oral examinations of the jaws every 3 weeks to monitor oral health and to assess radiographic lesion status, as previously performed [19, 23, 25].

### In vivo Oral Exams

To assess the severity of maxillary-localized PD lesions, oral exams were conducted every 3 weeks under isoflurane anesthesia (4%; Isospire, Dechra, Leawood, KS). Assessments focused on the lingual aspect of the interdental M2–M3 site, the primary location of localized PD in STD-diet rats [27]. Observers with standardized training who were blinded to treatment group and prior data performed each exam using 4× dental loupes. Each quadrant was assigned a Gross Quadrant Grade (GQG) score ranging from 0 to 4 (where 4 represents maximum severity) based on established criteria [19, 22, 23, 25] (**Supplemental Table 1**).

### In Vivo MicroCT Analysis of Maxillae

Whole-head scans were acquired from anesthetized rice rats every 3 weeks starting at baseline (i.e., initiation of VEH vs ZOL treatment) using a Skyscan 1176 MicroCT (Bruker, Kontich, Belgium) with the following acquisition settings: 80 kV, 311 µA, 2K resolution, 18 µm voxel size, 0.9° rotation step, and 360° tomographic rotation. Images were reconstructed using a filtered back-projection algorithm (NRecon, Bruker Skyscan, Kontich, Belgium) in accordance with the guidelines of the American Society for Bone and Mineral Research (ASBMR) [30]. The 2D images were digitally aligned in the mesiodistal and axial planes in an identical manner across all rats and imaging timepoints to ensure simultaneous visualization of all molars (DataViewer, Bruker Skyscan, Kontich, Belgium). The MicroCT evaluation consisted of both quantitative and qualitative analyses, as detailed below.

#### Qualitative Analysis

Serial 2D MicroCT slices of the whole maxillae were evaluated for the five radiographic features depicted in **Figure 1A** by board-certified oral and maxillofacial radiologists. Soundia *et al.* [21] scored these features using a 3-point scale (0 = absent, 1 = localized, 2 = extensive) to calculate a CRI ranging from 0 to 10. Because differentiating localized from extensive lesions within the rat maxilla’s specific volume proved challenging, we adopted a simplified 2-point binary scale (0 = absent, 1 = present). The sum of the individual scores of these five features yielded a modified CRI ranging from 0 to 5 for each animal.

#### Quantitative Analysis

Quantitative assessment was conducted as previously described [22–25], including the evaluation of bone structural variables using CTAn software (Bruker, Kontich, Belgium) [31–33]. Briefly, from a total of 900–1000 sagittal images of the entire head, a fixed set of 46 consecutive slices was selected to encompass the entire maxilla, extending from the palatal to the buccal surfaces. Quantitative analysis was focused on a specific rectangular region of interest (ROI) where MRONJ characteristically develops in this model. This ROI was bounded mesially by a vertical plane passing through the interradicular bone of M2, and distally by a vertical plane passing posterior to M3. The superior (dorsal) and inferior (ventral) boundaries were defined by longitudinal mesiodistal lines containing the bulk of the maxillary bone, including the alveolar and cortical plate [34]. Evaluated endpoints included Bone Volume (BV), Total Volume (TV), Bone Volume Fraction (BV/TV), Bone Thickness (B.Th), Bone Number (B.N), Bone Separation (B.Sp), volumetric Bone Mineral Density (BMD), Tissue Mineral Density (TMD), Total Porosity [Po(tot)], and Connectivity density (Conn.D), with all values reported as percentage change from baseline, like in past studies [31–33]. Although the ASBMR guidelines specify the terms trabecular thickness (Tb.Th), number (Tb.N), and separation (Tb.Sp), we adapted them here as bone thickness (B.Th), bone number (B.N), and bone separation (B.Sp). This modification accounts for the complex microarchitecture of the rodent maxilla, where cortical and trabecular bone intimately combine and their structural boundaries are virtually indistinguishable.

For the quantitative MicroCT analysis, data across all rat groups was expressed as a percentage change from the scan obtained 12 weeks before necropsy (baseline) (i.e., initiation of VEH vs ZOL treatment). For the PD/ZOL group, rats were strategically selected based on histopathologically confirmed MRONJ and prodrome outcomes. This selected group included all PD/ZOL rats treated for 12 and 9 weeks, along with two rats from the 6-week subgroup, analyzed at their respective time points. Additionally, quantitative MicroCT data was selectively compared in PD/ZOL rats with or without MRONJ. However, because the number of rats remaining in the prodrome within the 12-week PD/ZOL subgroup was limited (only 3 of 9), a 9-week baseline was established for these comparisons to maintain statistical power despite declining sample sizes.

### Euthanasia and Tissue Collection

Rice rats were euthanized by CO_2_ inhalation, followed by cervical dislocation. Blood was collected via cardiac puncture before cervical dislocation. Maxillae were excised and trimmed, and high-resolution photographs of the four quadrants were acquired [19, 23, 25].

### Gross Ex Vivo Analysis of Maxillary Lesions

The *ex vivo* oral exams were conducted to evaluate and score the severity of the maxillary lesions using high-resolution photographs of maxillae as previously described [19, 22, 25]. Oral lesions were defined using the *in vivo* oral exam criteria. All photographs were presented in a random order to treatment-blinded investigators (JIA, DBK) who were unaware of the in vivo oral exam results.

### Histopathologic Analysis

#### Specimen Selection, Preparation, and Examination of Maxillary Quadrant Sections

Hemi-maxillae were fixed in 4% paraformaldehyde at 4°C for 48 hours and then transferred to 70% ethanol. Hemi-maxillae were decalcified in 5% formic acid and embedded in paraffin for histologic and immunohistochemical evaluations [18, 22, 25]. Serial sections (4 µm thick) were cut in the mesiodistal plane at five intra-quadrant levels, spaced 250-300 µm apart, and stained with hematoxylin and eosin [19, 35]. A multi-level examination was conducted on each quadrant, covering the molar (M)1–M3 area, with a primary focus on the M2–M3 interdental region. This assessment included the palatal (levels 1 and 2), interdental (levels 3 and 4), and buccal (level 5) regions. Each quadrant was assigned a PD score based on established criteria [19, 22, 23, 25] (Supplemental Table 2). Analysis was conducted on randomly presented sections, by a single observer (JIA) who was blinded to the treatment groups and unaware of the clinical GQG findings.

#### Definition of MRONJ and Quantification of Necrotic Bone

We used a histopathologic approach to diagnose MRONJ as previously described (Supplemental Table 2) [19, 22, 23, 25]. Exposed bone was defined by the absence of overlying gingival epithelium and lamina propria [16, 18, 19]. Necrotic bone was recognized through 1) a pattern recognition approach [36–38], and 2) specific criteria from preclinical MRONJ studies, which require a bone matrix region containing ≥10 adjacent lacunae that are either empty or contain pyknotic osteocyte nuclei or cellular debris [39, 40].

#### Analysis and Statistics

Sex was not evaluated as a primary biological variable because MRONJ shows no sexual predilection in this model [23, 41]. Therefore, data were pooled, and sex ratios were balanced across groups to ensure consistency. To account for marked sexual dimorphism, in which males are 50–80% larger than females [34, 42], MicroCT outcomes were expressed as percentage changes from baseline to prevent size discrepancies from skewing the endpoints.

Normality and homogeneity of variance of ordinal data were assessed to determine the appropriateness of parametric tests; non-parametric alternatives were used when assumptions were violated.

Continuous data are presented as mean ± SD. Data distributions were evaluated for normality and homogeneity of variance to determine the appropriateness of parametric tests; non-parametric alternatives were applied when these assumptions were violated.

Maxillary lesion severity was evaluated via the Kruskal-Wallis test with Dunn’s post hoc comparisons. Quantitative MicroCT variables across all experimental groups were analyzed using a mixed-effects model via residual maximum likelihood (REML) estimation.

Quantitative MicroCT variables between PD/ZOL rats with MRONJ versus No-MRONJ were analyzed using the Mann-Whitney non-parametric test. Categorical variables, including MRONJ prevalence, and qualitative MicroCT data were analyzed using Fisher’s exact test. CRI data were analyzed using a Friedman test with Dunn’s multiple comparisons. To control the accumulation of Type I errors inherent in multiple parallel comparisons, the false discovery rate (FDR) was controlled using the Benjamini, Krieger, and Yekutieli two-stage linear step-up procedure, or the standard Benjamini-Hochberg procedure. Statistical significance was defined by an FDR-adjusted threshold of *q* < 0.05. All statistical analyses were performed using GraphPad Prism (version 11.0.1).

## Results

### General Observations

All rats completed the study uneventfully. No significant clinical concerns were observed associated with BW loss, body condition score (BCS), or signs of pain/distress. From weaning (at 4 weeks of age) through adulthood, all rats exhibited normal growth patterns, characterized by sustained increases in BW and BCS within the optimal range of 4 to 6.

### In Vivo Oral Exams

Prior to initiation of ZOL or VEH treatment at ∼16 weeks of age, all rats included in the STD diet groups (PD/VEH and PD/ZOL) were confirmed to exhibit maxillary oral lesions in the M2-M3 region, with a GQG of ≥1 in one or both hemimaxillae (inclusion criteria for localized PD) [23, 25]. In contrast, and as expected from previous studies [25] HSF diet-fed rats (PD-Free/ZOL and PD-Free/VEH) were free of PD at age 16 weeks and remained lesion-free throughout the experiment, except for one PD-Free/ZOL rat that developed a GQG 1 maxillary lesion (**Figure 1D**).

PD/ZOL rats always exhibited higher GQG scores than the PD-free groups (**Figure 1D**). These differences were highly significant (p ≤ 0.0001) at all time points, except at 12 weeks versus PD-Free/ZOL rats, where p = 0.0002 (**Figure 1D**). The PD/VEH group had higher GQG scores than both PD-Free/ZOL and PD-Free/VEH rats at baseline (both p = 0.007), 6 weeks (both p ≤ 0.0001), 9 weeks (both p = 0.033), and 12 weeks (p = 0.008 and p = 0.025), respectively (**Figure 1D**). The differences in PD scores between the PD/ZOL and PD/VEH rats were not significant at any time point. Within the PD/ZOL group, a significant increase in lesion severity relative to baseline was observed only after 12 weeks (p = 0.046). Conversely, PD/VEH rats showed no significant changes in lesion severity over the 12-week study period (**Figure 1D**).

#### MRONJ and Stage 0 (Prodromal Phase) Prevalence in “At-Risk” PD/ZOL Rice Rats

Our previous study demonstrated that 100% of rice rats with localized PD develop MRONJ following 18-24 weeks of exposure to oncologic doses of ZOL. [19]. Consequently, all PD/ZOL rats lacking an MRONJ diagnosis during the designated “at-risk” window (weeks 3-12) were classified as being in the *prodromal phase*.

In a companion manuscript submitted elsewhere, we specifically characterized the MRONJ prodrome using histopathologic evaluation of the maxillae to diagnose PD/ZOL rats with MRONJ, thereby identifying Stage 0 rats as those without MRONJ. MRONJ developed only in PD/ZOL rats (n=11). Its prevalence increased with time: 0% (0/9) at 3 weeks, 22% (2/9) at 6 weeks, 33% (3/9) at 9 weeks, and 67% (6/9) at 12 weeks (**Figure 1E**; dark orange portions of bars). Correspondingly, the remaining PD/ZOL rats with no MRONJ (n=25), comprising 100% (9/9) at 3 weeks, 78% (7/9) at 6 weeks, 67% (6/9) at 9 weeks, and 33% (3/9) at 12 weeks, constituted the subpopulation classified as prodromal (*Stage 0*) (**Figure 1E**; light orange with dotted-pattern portions in bars). In addition, MRONJ was not detected in any rats in the PD/VEH, PD-free/VEH, and PD-free/ZOL groups (**Figure 1E**; unfilled bars). **Figure 1F** shows representative photomicrographs from PD/ZOL rice rats with MRONJ and from PD/ZOL rice rats with a GQG3 but no MRONJ in the maxillary M2–M3 region. In MRONJ lesions, gingival epithelial ulceration exposes necrotic alveolar bone, characterized by confluent empty osteocyte lacunae and frequent adherent bacterial colonies, whereas GQG3 lesions in non-MRONJ rats display a hyperplastic yet continuous gingival epithelium overlying viable alveolar bone, with most lacunae containing viable osteocyte nuclei without lacunar debris.

#### In Vivo MicroCT Analysis of Maxillae

##### Qualitative MicroCT

Forty-six (46) serial 2D MicroCT slices of the maxillary M2–M3 region were evaluated *in vivo* based on the five radiographic features shown in **Figures 1A and 2A**. Furthermore, a modified version of the CRI, previously described by Soundia *et al*.[21], was calculated. **Figure 2A** depicts representative MicroCT images showing the five distinct radiographic features used in the qualitative analysis.

**Figure 2.**
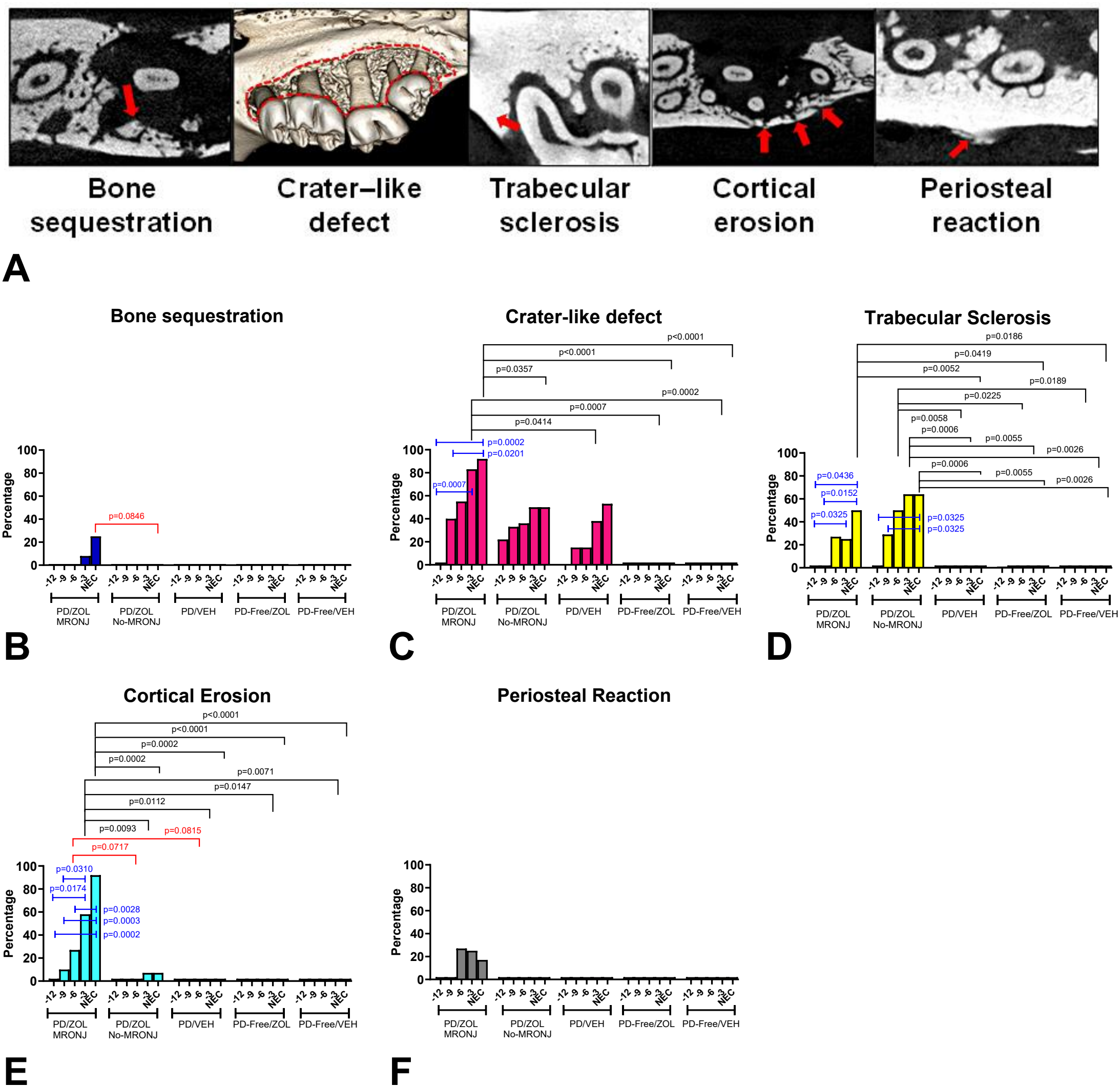
Longitudinal qualitative *in vivo* MicroCT analysis of the maxillary molar (M)2-3 region in rice rats during the experimental period before the rats were sacrificed. (**A**) Representative MicroCT images illustrating five distinct radiographic features evaluated as potential predictors of clinical MRONJ in rice rats across different experimental groups. Bar graphs display the percentage frequency of (**B**) bone sequestration, (**C**) crater-like defects, (**D**) trabecular sclerosis, (**E**) cortical erosion, and (**F**) periosteal reactions across multiple time points (baseline: −12, −9, −6, and −3 weeks, and at necropsy). Lines indicate statistically significant pairwise comparisons (above *P* < 0.05) both within the same group across time points and between different groups at identical time points. Data was analyzed using Fisher’s exact test.

Fisher’s exact tests showed a trend toward increased bone sequestration in PD/ZOL rats with MRONJ versus PD/ZOL No-MRONJ rats (p = 0.0846; **Figure 2B**).

Crater-like defects at the necropsy time point were more frequent in PD/ZOL MRONJ rats than in PD/ZOL No-MRONJ (P = 0.0357), PD-Free/ZOL, and PD-Free/VEH rats (both p˂ 0.0001; **Figure 2C**). At −3 weeks, PD/ZOL MRONJ rats showed a higher frequency of crater-like defects than at the same time-point in PD/VEH (p = 0.0414), PD-Free/ZOL (P = 0.0007), and PD-Free rats (P = 0.0002), while PD/ZOL No-MRONJ did not differ from PD/VEH, PD-Free/ZOL, or PD-Free/VEH (**Fig. 2C**). The longitudinal evaluation within the PD/ZOL MRONJ rats showed that this group had higher frequency of crater-like defects at week −3 and necropsy than at week −12 (p = 0.0007; p = 0.0002), and at necropsy than at week −9 (p = 0.0201; **Figure 2C**).

For trabecular sclerosis, no differences were detected between PD/ZOL MRONJ and PD/ZOL No-MRONJ rats, but both groups showed higher frequencies at necropsy than PD/VEH (p = 0.0052; p = 0.0006); PD-Free/ZOL (p = 0.0419; p = 0.0055), and PD-Free/VEH (p = 0.0186; p = 0.0026; **Figure 2D**). PD/ZOL No-MRONJ rats also showed higher frequencies at week −3 and week −6 versus PD/VEH (P = 0.0006; p = 0.0058), PD-Free/ZOL (p = 0.0055; p = 0.0225), and PD-Free/VEH rats (p = 0.002; 6p = 0.0189; **Figure 2D**).

Cortical erosion was more frequent in PD/ZOL MRONJ rats at necropsy than PD/ZOL No-MRONJ, PD/VEH rats (both p = 0.0002), and PD-Free/ZOL and PD-Free/VEH rats (both p˂ 0.0001) (**Figure 2E**). At week −3, cortical erosion in PD/ZOL MRONJ rats showed a higher frequency than PD/ZOL No-MRONJ (p = 0.0093), PD/VEH (p = 0.0112), PD-Free/ZOL (p = 0.0147), and PD-Free/VEH (p = 0.0071) rats, with trends at week −6 versus PD/ZOL No-MRONJ (p = 0.0717) and PD/VEH (p = 0.0815) rats. PD/ZOL No-MRONJ rats did not differ from PD-Free/ZOL or PD-Free/VEH rats in this MicroCT feature (**Figure 2E**).

In addition, no significant differences in periosteal reaction were observed between groups or within each group across time points (**Figure 2F**).

We also analyzed longitudinal changes in the prevalence of these five radiographic features within each experimental group to assess patterns of variation over time. We found that PD/ZOL MRONJ rats had more crater-like defects at necropsy than at weeks −9 (p = 0.0201) and −12 (p = 0.0002), and at Week −3 than Week −12 (p = 0.0007; **Figure 2C**). For trabecular sclerosis, within-group analysis showed that PD/ZOL MRONJ rats had higher frequencies at necropsy than at weeks −9 and −12 (p = 0.0152; p = 0.0436), and at Week −3 than at Week −12 (p = 0.0325; **Figure 2D**). In PD/ZOL No-MRONJ rats, trabecular sclerosis was more frequent at necropsy than at Weeks −9 and −12 (both p = 0.0325; **Figure 2D**). Longitudinal evaluation of the PD/ZOL MRONJ rats revealed a significantly higher frequency of cortical erosion at necropsy and Week −3 than at week −12 (p = 0.0002; p = 0.0174) and week −9 (p = 0.0003; p = 0.0310), and at necropsy than at week −6 (p = 0.0028; **Figure 2E**).

We also calculated the maxillary CRI using the five predefined radiographic features. In PD/ZOL MRONJ rats, CRI rose progressively from week −12 to necropsy (**Figure 3A**). Specifically, the CRI scores at weeks −6, −3, and at necropsy were significantly higher than those recorded in week −12 (p = 0.006; p = 0.0002; p = 0.0002; **Figure 3A**). Furthermore, CRI scores at week −3 and at necropsy were higher than at week −9 (p = 0.033; p = 0.024; **Figure 3A**). In PD/ZOL No-MRONJ rats, CRI differed only between week −12 and necropsy (P = 0.0224; **Figure 3B**). No time-dependent CRI changes were observed in PD/VEH, PD-Free/ZOL, and PD-Free/VEH groups (**Figure 3C-E**).

**Figure 3.**
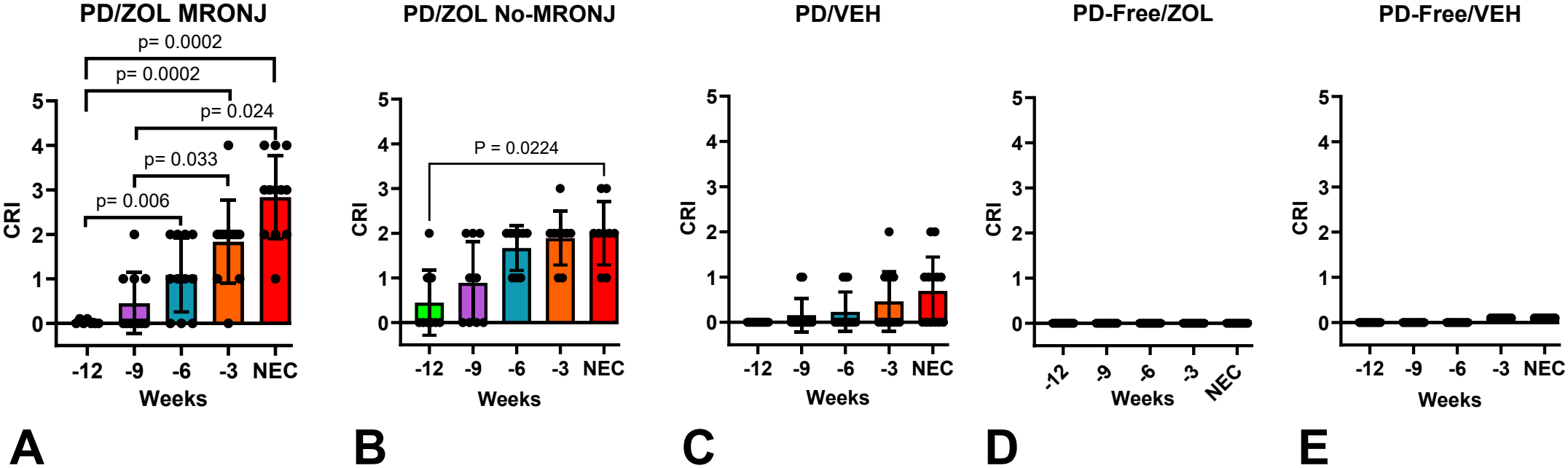
Cumulative Radiographic Index (CRI) tracking five distinct radiographic features across the groups. Bar graphs display the modified CRI, ranging from 0 to 5 for each rat, across the experimental groups: (**A**) rice rats with localized periodontitis (PD) treated with ZOL that develop MRONJ (PD/ZOL MRONJ); (**B**) rice rats with localized periodontitis (PD) treated with ZOL that did not develop MRONJ, representing the prodrome stage (PD/ZOL No-MRONJ); (**C**) rats with localized PD receiving VEH (PD/VEH); (**D**) PD-free rice rats treated with ZOL (PD-free/ZOL and (**E**) PD-free rice rats treated with vehicle (PD-free/VEH). Serial 2D MicroCT slices were evaluated by certified oral and maxillofacial radiologists for five radiographic features (bone sequestration, crater-like defects, trabecular sclerosis, cortical erosion, and periosteal reactions; see Supplemental Tab and Fig. 1A) using a simplified 2-point binary scale (0 = absent, 1 = present). The CRI represents the sum score of these five features. Data was analyzed using a Friedman test followed by Dunn’s multiple comparisons test. *P* < 0.05 was considered statistically significant.

Between groups, the CRI was higher in PD/ZOL MRONJ rats than in PD/ZOL No MRONJ rats only at necropsy (P = 0.0481; **Figure 3A, B**). Relative to PD/VEH rats, we observed that PD/ZOL MRONJ rats exhibited higher CRI at Week −6 (p = 0.0069), Week −3 (p = 0.0005), and necropsy (p < 0.0001 **Figure 3A, C**), and PD/ZOL No-MRONJ rats also exhibited significantly higher CRI scores than PD/VEH rats at Week −6, Week −3, and necropsy (p < 0.0001, p = 0.0002, and p = 0.0019) **Figure 3B, C**).

#### Quantitative MicroCT

:(;q = 0.0193; **Figure 2A**).

##### Quantitative MicroCT

Longitudinal analysis of the maxillary M2-M3 region showed that PD/ZOL rats had significantly greater percentage increases in BV/TV (relative to week −12) than PD/VEH rats at week −6 (q = 0.0205), −3 (q = 0.0007), and at necropsy (q = 0.0054).

Furthermore, PD/ZOL rats showed greater percentage increases in BV/TV than PD-Free/VEH at weeks −6 (q = 0.0205) and −3 (q = 0.0440; **Figure 4A**). In addition, PD/VEH rats showed greater BV/TV relative increases at week −3 than PD-Free/ZOL (q = 0.0440) and PD-Free/VEH (q = 0.0440) rats (**Figure 4A**).

**Figure 4.**
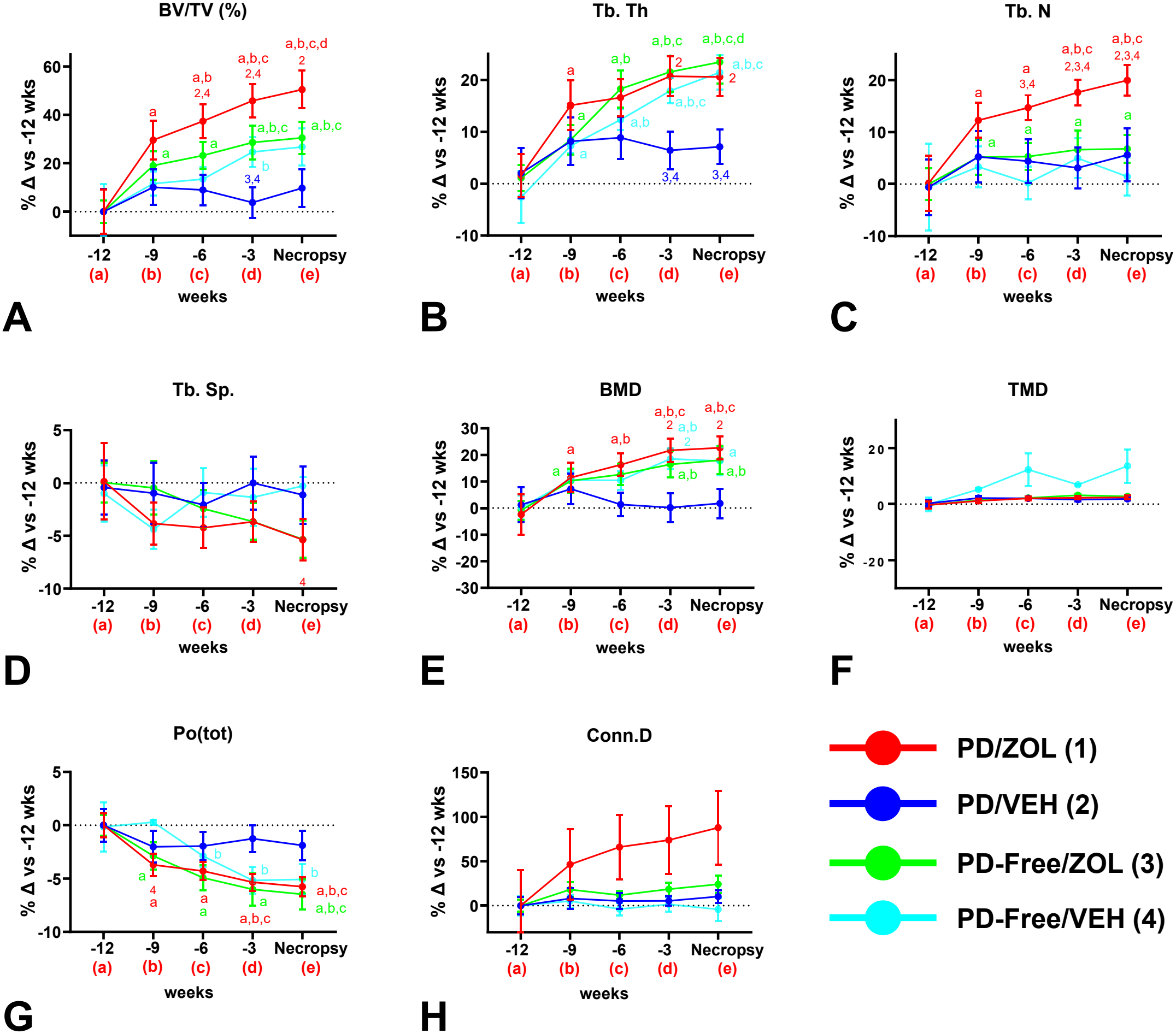
Longitudinal quantitative analysis of radiographic variables (**A–H**) in the maxillary M2–M3 region. Scans containing volumes of interest were acquired by *in vivo* MicroCT during the prodromal and onset phases of MRONJ. Experimental groups included rice rats with localized periodontitis (PD) treated with zoledronic acid (ZOL) for 3–12 weeks (PD/ZOL); rice rats with localized PD treated with saline for 12 weeks (PD/VEH); rats without PD treated with ZOL (PD-free/ZOL); PD-free rats treated with saline (PD-free/VEH). Longitudinal analyses of structural and densitometric variables included: bone volume fraction (BV/TV, %), trabecular thickness (Tb.Th), trabecular number (Tb.N), trabecular separation (Tb.Sp), bone mineral density (BMD), tissue mineral density (TMD), total porosity [Po(tot)], and connectivity (Conn). Data are means ± SEM of percent change from baseline at 12 weeks before necropsy (week –12). Color-coded numbers (1–4) correspond to the PD/ZOL, PD/VEH, PD-Free/ZOL, and PD-Free/VEH groups, respectively. A number plotted at a specific time point indicates a significant difference relative to that group. Letters (a–e) indicate specific time points (weeks −12, −9, −6, −3, and necropsy). A letter plotted at a time point indicates a significant within-group difference compared to that reference time point. Statistical analyses were performed using a Mixed-Effects Model (REML). The Benjamini, Krieger, and Yekutieli two-stage linear step-up procedure was applied for multiple comparisons, with a false discovery rate (FDR) threshold of (q < 0.05).

Within the PD/ZOL group, BV/TV increased significantly relative to week −12 at weeks −9 (q = 0.0009), −6 (q = 0.0053), and −3 (q = 0.0053), as well as at necropsy (q = 0.0055; **Figure 4A**). Further increases were observed from week −9 to weeks −6 (q = 0.0345), −3 (q = 0.0053), and to necropsy (q = 0.0053), and from week −6 to week −3 (q = 0.0007) and necropsy (q = 0.0009; **Figure 4A**). BV/TV also increased over time in the PD-Free/ZOL group. Relative to week −12, significantly greater percentage changes were observed at weeks −9, −6, and −3 and at necropsy (all q < 0.0001). Additional increases occurred from week −9 to week −3 (q = 0.0092) and necropsy (q = 0.0054), and from week −6 to week −3 (q = 0.0200) and necropsy (q = 0.0130; **Figure 4A**). In PD-Free/VEH rats, BV/TV increased from week −9 to week −3 (q = 0.0252; **Figure 4A**).

For Tb.Th, PD/ZOL rats had a significantly greater percentage increase than PD/VEH at both −3 weeks (q = 0.0182) and necropsy (q = 0.0121; **Fig. 4B**). The PD/VEH group showed higher percentage increases than both PD-Free/ZOL and PD-Free/VEH groups at −3 weeks (q = 0.0182; q = 0.0184, respectively) and necropsy (q = 0.0110 for both). Within the PD/ZOL group, the percentage increase in Tb. Th. was significantly greater at −9 weeks compared to −12 weeks (q = 0.0074), but relatively stable thereafter through the necropsy point (**Fig. 4B**). In both the PD-Free/ZOL and PD-Free/VEH groups, Tb. Th steadily increased across various points (**Figure 4B**). Compared to the −12 week point, both groups showed significant rises at −9 weeks (q = 0.001; q = 0.0486), −6 weeks (q<0.0001; q = 0.0257), −3 weeks (q<0.0001; q = 0.0125), and necropsy (q<0.0001; q = 0.0125). Furthermore, incremental longitudinal increases occurred from −9 to −6 weeks (q = 0.0027; q = 0.0125), from −3 to 0 weeks (q = 0.0011; q = 0.0017), and at necropsy (q = 0.0011; q = 0.0017). Similar increases were observed from −6 weeks to −3 weeks (q = 0.0026; q = 0.0440) and to necropsy (q = 0.0025; q = 0.0017). In addition, the PD-Free/ZOL rats showed an additional significant increase from −3 weeks to necropsy (q = 0.0210; **Figure 4B**).

For Tb.N, PD/ZOL rats had higher percentage increases than PD-Free/ZOL and PD-Free/VEH rats at −6 weeks (q = 0.0290; q = 0.0092; **Figure 4C**), and higher percentage increases than PD/VEH, PD-Free/ZOL, and PD-Free/VEH rats at −3 weeks (q = 0.0254; q = 0.0349; q = 0.0323) and necropsy (q = 0.0351; q = 0.0060; q = 0.0045). Within the PD/ZOL rat group, Tb.N increased vs. −12 weeks at −9 weeks (q = 0.0024), −6 weeks (q = 0.0024), −3 weeks (q = 0.0024), and necropsy (q = 0.0016), with additional rises from −9 weeks to −3 weeks (q = 0.0236) and to necropsy (q = 0.0028), and from −6 weeks to −3 weeks (q = 0.0312) and to necropsy (q = 0.0028; **Figure 4C**). Within PD-Free/ZOL rats, Tb.N was greater than −12 weeks at −9, −6, and −3 weeks (all q = 0.0315) and necropsy (q = 0.0476; **Figure 4C**).

For BMD, PD/ZOL rats had a significantly greater percentage increase than PD/VEH rats at both −3 weeks (q = 0.0234) and at necropsy (q = 0.0382). Furthermore, PD-Free VEH rats showed a significantly higher percentage increase than PD/VEH rats at −3 weeks (q = 0.0290; **Figure 4E**).

Within PD/ZOL rats, BMD increased vs. −12 at −9 weeks (q = 0.0489), −6 weeks (q = 0.0349), −3 weeks (q = 0.0324), and necropsy (q = 0.0162), with additional gains from −9 weeks to −6 weeks (q = 0.0349), −3 weeks (q = 0.0108), and necropsy (q = 0.0061), and from −6 weeks to −3 weeks (q = 0.0018) and to necropsy (q = 0.0006; **Figure 4E**). PD-Free/ZOL rats likewise rose vs. −12 weeks at −9 weeks (q = 0.0009), −6 weeks (q = 0.0003), −3 weeks (q = 0.0003), and necropsy (q = 0.0009), with further increases from −9 weeks to −3 weeks (q = 0.0410) and to necropsy (q = 0.0452; **Figure 4E**). In addition, PD-Free/VEH rats showed higher percentage differences in BMD vs. −12 weeks at −3 weeks and necropsy (both q = 0.0147), and from −9 weeks to −3 weeks (all q = 0.0147; **Figure 4E**).

For Po(tot), PD/ZOL rats only showed a lower percent change vs −12 weeks than PD-Free/VEH rats at −9 weeks (q = 0.0081; **Figure 4G**). Within PD/ZOL group, Po(tot) declined progressively: vs. −12 weeks, at −9 weeks (q = 0.0003), −6 weeks (q = 0.0026), −3 weeks (q = 0.0026), and necropsy (q = 0.0026), with further decreases from −9 weeks to −3 weeks (q = 0.0268) and to necropsy (q = 0.0101), and from −6 weeks to −3 weeks (q = 0.0008) and to necropsy (q = 0.0016; **Figure 4G**). In PD-Free/ZOL rats, Po(tot) decreased from −12 weeks to 9 weeks (q = 0.0025), −6 weeks (q = 0.0001), −3 weeks (q = 0.0002), and necropsy (q = 0.0002), then from −9 to necropsy (q = 0.0473) and from −6 weeks to necropsy (q = 0.0364; **Figure 4G**). In addition, in PD-Free/VEH rats, Po(tot) fell from −9 weeks to −6 weeks (q = 0.0175), −3 weeks (q = 0.0128), and necropsy (q = 0.0175; **Figure 4G**).

No significant differences between rat groups or within each group over time were detected for Tb.Sp, TMD, and Conn.D (**Figures 4D, F, H)**.

Finally, stratifying PD/ZOL rats by condition (MRONJ vs. No-MRONJ) revealed no differences in any of the *in vivo* MicroCT variables at any time point.

For the longitudinal assessment, percentage differences within the rat groups were calculated compared to week −9 rather than to week −12 because only 9 rats were scanned within this time point

Indeed, BV/TV, Tb.Th, Tb.N, BMD, Po(tot), Conn, Tb.Sp and TMD did not differ between subgroups, and their longitudinal percentage change trajectories from −12 weeks were comparable (**Figures 5A–H**).

**Figure 5.**
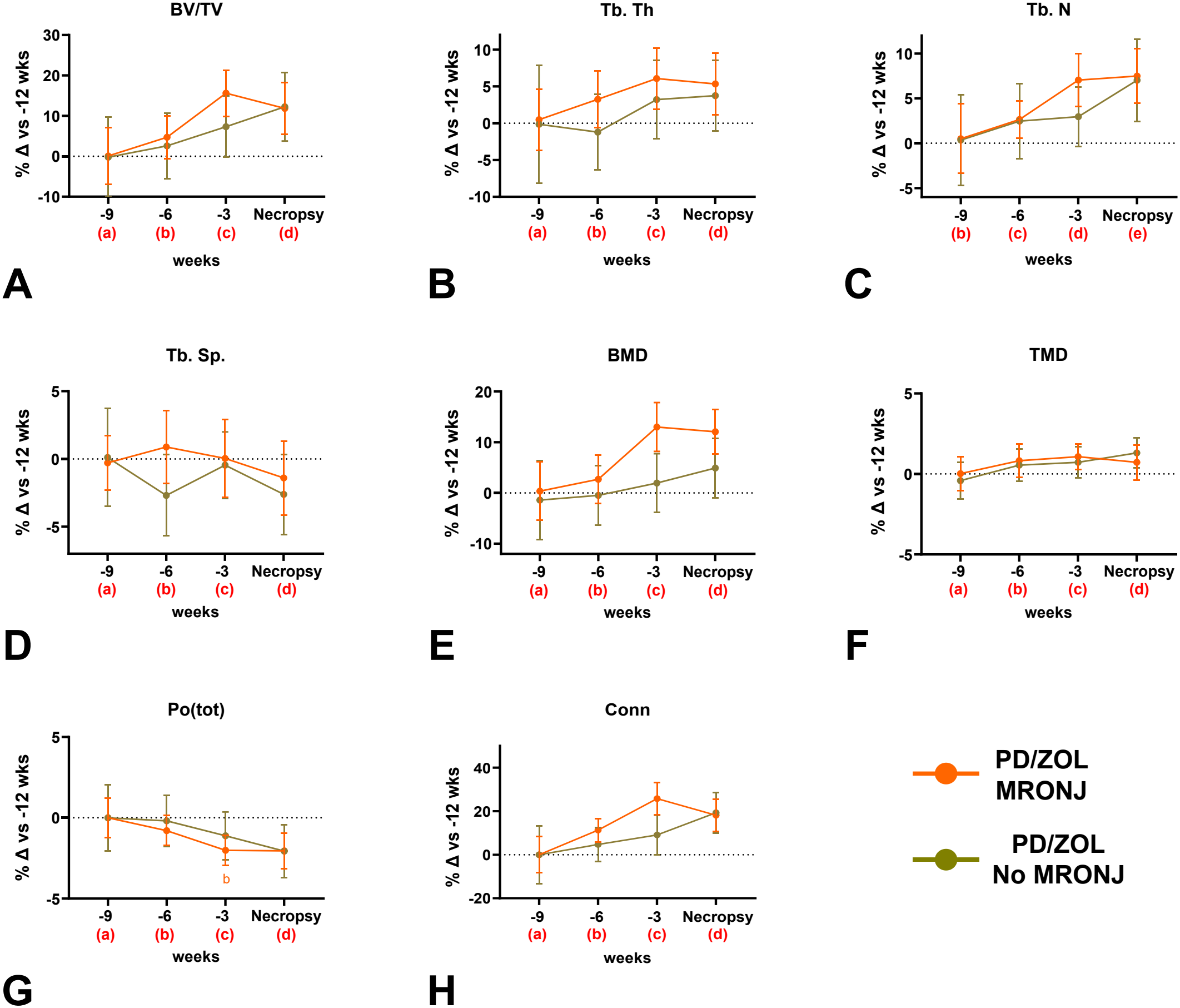
Longitudinal quantitative analysis of radiographic variables (A–H) in the maxillary M2–M3 region of rice rats with localized periodontitis (PD) and treated with ZOL stratified by final diagnosis (MRONJ vs. No-MRONJ). Scans containing volumes of interest were acquired by *in vivo* MicroCT during the prodromal and onset phases of MRONJ. Experimental groups included rice rats with localized periodontitis (PD) treated with zoledronic acid (ZOL) for 3–12 weeks (PD/ZOL; rice rats with localized PD treated with saline for 12 weeks (PD/VEH); rats without PD treated with ZOL (PD-free/ZOL); PD-free rats treated with saline (PD-free/VEH). Longitudinal analyses of structural and densitometric variables included: bone volume fraction (BV/TV, %), trabecular thickness (Tb.Th), trabecular number (Tb.N), trabecular separation (Tb.Sp), bone mineral density (BMD), tissue mineral density (TMD), total porosity [Po(tot)], and connectivity (Conn).Measured parameters: BV/TV (%), Tb.Th (trabecular thickness), Tb.N (trabecular number), Tb.Sp (trabecular separation), BMD (bone mineral density), TMD (tissue mineral density), Po(tot) (total porosity), Conn (connectivity). Data are marginal means ± SEM of percent change from baseline at 9 weeks before necropsy (week –9). Quantitative MicroCT variables were compared between PD/ZOL rats with MRONJ and those with No-MRONJ using the Mann-Whitney nonparametric test; *P* < 0.05 was considered statistically significant.

## Discussion

This is the first preclinical study to investigate longitudinally the radiographic changes that occur during the prodromal (Stage 0) phase of MRONJ.

Using a rice rat model, our findings demonstrate that while all rats with preexisting localized PD treated with ZOL progress toward MRONJ [19], radiographic signatures of this progression diverged between qualitative and quantitative MicroCT analyses. Quantitative MicroCT analysis revealed significant, time-dependent increases in BV/TV, Tb.Th, Tb.N, and BMD, alongside decreased porosity in PD/ZOL rats. However, these quantitative changes were observed across all ZOL-treated groups and did not distinguish prodromal Stage 0 from overt clinical MRONJ. In contrast, qualitative radiographic analysis demonstrated diagnostic value by identifying distinct differences in the frequency of specific radiographic features between PD/ZOL rats that progressed to MRONJ and that remained at Stage 0. In particular, the frequency of cortical erosion was significantly elevated in the MRONJ rat group starting three weeks before the study’s end, marking it as an early predictor of disease. This was complemented by a significant increase in crater-like defects observed at the time of necropsy.

The diagnostic utility of qualitative assessment is further supported by CRI findings. While the PD/ZOL No-MRONJ (Stage 0) group only exhibited a significant increase at the final necropsy time point, PD/ZOL rats with MRONJ demonstrated a distinct radiographic trajectory much earlier. Indeed, CRI scores in the MRONJ rat group increased progressively, showing significant elevations at 6 and 3 weeks before necropsy compared to baseline (week −12). This divergence suggests that a high cumulative CRI during the prodromal phase serves as a threshold indicator for the transition to overt bone exposure in this model. The specificity of this index to disease progression is further underscored by the lack of longitudinal changes in the PD/VEH, PD-Free ZOL, and PD-Free/VEH groups, confirming that the elevated CRI is not merely a reflection of antiresorptive exposure or localized PD, but rather a biomarker of the synergistic pathogenesis of these components leading to MRONJ.

Stage 0 MRONJ presents a significant diagnostic challenge, as patients suffer from debilitating symptoms like pain and swelling without the hallmark clinical sign of exposed necrotic bone [1]. The present investigation sought to bridge the preclinical-clinical gap by aligning our experimental outcomes with the clinical parameters established by Soundia *et al.* [21]. In their retrospective analysis of 23 symptomatic patients on bone-modifying agents (BMAs), Soundia *et al.* [21] utilized Cone Beam Computed Tomography (CBCT) scans to evaluate five distinct radiographic features. Their most striking finding was that radiographic bone sequestration was a highly reliable predictor of disease progression: 90% of Stage 0 patients who progressed to clinical bone exposure (Stages 1–3) presented with sequestration at their initial visit and typically progressed within a mean of 3.9 months. In our study, we adapted the CRI used by Soundia et al. [21] to suit the rat model. While the clinical study utilized a 3-point scale to distinguish localized from extensive lesions, the small volume of the rat maxilla necessitated a simplified binary scale (0 = absent, 1 = present) to ensure diagnostic sensitivity. Interestingly, our preclinical results showed notable departures from the clinical observations. While Soundia et al. [21] identified sequestration as the primary prognostic marker, our model showed a trend toward significance (p = 0.0846) when comparing PD/ZOL rats that developed MRONJ with those that did not develop MRONJ. In contrast, our findings suggest that cortical erosion and crater-like defects may serve as earlier radiographic predictors of MRONJ in this preclinical model. This discrepancy may reflect the accelerated bone metabolism in rodents or the potential for these erosive features to precede the formation of a formal sequestrum. Nevertheless, our data reinforces the conclusion of Soundia *et al.* [21] that advanced radiographic imaging is essential for distinguishing early-stage MRONJ from common dental pathologies, which, in both studies, were shown to have significantly fewer and less severe abnormalities.

In a rice rat model, only ZOL-treated animals with pre-existing localized PD progressed, showing time-dependent increases in MRONJ prevalence (from 0% at 3 weeks to 67% at 12 weeks), whereas all controls remained MRONJ-free, and PD/VEH lesions were largely stable.

### Clinical Context and Pathophysiological Considerations

The incidence of MRONJ varies substantially based on the patient’s therapeutic indication and cumulative dose, with a significantly higher risk observed in the oncology population. Among cancer patients receiving bone-modifying agents (BMAs), reported rates range from 1.8% to 5%, though cumulative risk can reach 18% depending on the duration of follow-up [42–45]. In contrast, MRONJ is rare in patients treated for osteoporosis. For nitrogen-containing bisphosphonates (N-BPs), the annual risk is estimated at 0.02%–0.05%, with a 10-year cumulative risk of 0.45% [42–46]. For denosumab, the annual risk ranges from 0%–0.28%, with a 10-year cumulative risk of 0.1%–2.8% [46, 47]. Despite these differing clinical manifestations and incidences, evidence suggests that these populations share common multifactorial pathophysiological mechanisms triggered by the inhibition of bone resorption [1, 7, 8, 11, 58, 63, 71]. The scale of the population at risk is substantial and growing. Between 2010 and 2016, over 400,000 patients in the U.S. were diagnosed with metastatic disease [48], with a 41.4% increase in incidence noted through 2019 [49]. Simultaneously, osteoporosis affects approximately 200 million people worldwide [50]. As global life expectancy rises and access to potent antiresorptive (pAR) therapies improves, the number of patients exposed to these medications, and thus at risk for MRONJ, is expected to increase significantly.

### Staging and the Diagnostic Importance of Imaging

MRONJ is classified into four stages (0–3) based on clinical and radiographic severity, though progression is not always linear [1, 8]. Stage 0 is a stage characterized by intact mucosa and an absence of exposed bone but accompanied by nonspecific clinical pain and radiographic findings. Once bone exposure or a probing fistula occurs, the disease is classified as one of Stages 1–3. Stage 1 remains asymptomatic, while Stage 2 is characterized by pain and active infection (e.g., swelling or purulent discharge). Stage 3 represents the most advanced presentation, where necrosis extends beyond the alveolar process, potentially resulting in pathologic fractures, extraoral fistulas, or sinus communications [1, 8, 51, 52]. The 2022 AAOMS position paper reaffirmed that radiographic evaluation is a cornerstone of MRONJ diagnosis [1]. Imaging modalities range from standard two-dimensional panoramic and periapical radiographs to advanced three-dimensional tools such as computed tomography (CT), cone-beam computed tomography (CBCT), MRI, or PET/CT for complex cases [52–56]. In Stage 0, imaging is particularly critical because clinical bone exposure is absent. Key prodromal features include osteosclerosis of the alveolar or basilar bone, thickening of the lamina dura (narrowing of the periodontal ligament space), and persistent extraction sockets [1, 8, 51, 54, 57]. As the disease progresses to Stages 1 and 2, findings become more localized to the alveolar bone and may include resorption or bone loss not attributable to chronic periodontitis. For Stage 3, advanced 3D visualization is essential to delineate the extent of necrosis and identify large sequestra or osteolysis extending into the mandibular ramus or maxillary sinus [51, 52, 58, 59].

### Translational Relevance of the Rice Rat Model

Consistent with clinical observations in humans, the development of MRONJ in rice rats appears to require a synergy of systemic and local factors: systemic exposure to BMAs (e.g., ZOL) and the presence of a local oral risk factor, such as periodontitis (PD) or dentoalveolar surgery [7, 10, 15, 16, 27, 60–65].

While clinical practice guidelines established in 2007 aimed to eliminate oral risk factors prior to initiating pAR treatment, MRONJ remains a significant clinical challenge [66]. Notably, not all ZOL-treated rats in our model developed MRONJ within the study period, mirroring the complex, multifactorial etiology observed in humans. While the 2022 update acknowledges the diagnostic value of skeletal changes, it reinforces the caution established in 2014: radiographic features must be strictly correlated with clinical history and medication exposure to avoid “false positive” diagnoses. Imaging alone, without clinical bone exposure or a probing fistula, does not meet the full case definition unless the patient is specifically categorized within the Stage 0 precursor variant [8, 51, 52, 55, 67].

Our findings in the rice rat model further validate the use of qualitative radiographic markers, such as cortical erosion and crater-like defects, as vital tools for identifying this elusive “Stage 0” population before overt clinical failure occurs.

### Study Limitations

While this study provides the first multifaceted, *in vivo* longitudinal characterization of the MRONJ prodrome in an animal model, various limitations warrant acknowledgment.

*First*, the statistical power of certain analyses was constrained by the sample size after stratification. When the PD/ZOL group was subdivided into those who developed histopathologic MRONJ and those who remained in the prodromal (No-MRONJ) stage, the resulting subgroup sizes were limited at Weeks −9, −6, −3, and Necropsy. This reduction in the number of subjects per category may have compromised the statistical power required to detect subtle differences.

*Second*, the cross-sectional euthanasia schedule utilized to obtain histopathologic and cellular data created a discrepancy in the amount of longitudinal radiographic data available for each subgroup. Rats euthanized at Necropsy underwent five *in vivo* MicroCT scans, while those euthanized at earlier points (Week −3, Week −6, Week −9 and Week −12) received four, three, two, and one scans, respectively. Consequently, rats with longer treatment durations provided more robust longitudinal information. Furthermore, when evaluating the transition from the prodrome to clinical disease, the 12-week subgroup had to be largely excluded from the No-MRONJ comparisons because 67% of those rats had already developed overt lesions. This left an insufficient number of No-MRONJ rats at the final time point for a meaningful comparison. To maintain data integrity, the quantitative MicroCT analysis comparing MRONJ vs. No-MRONJ status was restricted to the window starting at Week −9 rather than the full 12-week duration.

Third, our classification of the “prodromal phase” (Stage 0) relies on the assumption that all PD/ZOL rats currently lacking bone exposure would eventually progress to clinical MRONJ if given sufficient time. While our previous research demonstrated that 100% of rice rats in this model which uses an oncology dose of ZOL, develop MRONJ by 18–24 weeks, biological variability remains a factor. It is possible that an unknown subset of rats classified here as “prodromal” might have resistance to the development of MRONJ and would not ever have progressed to bone exposure, potentially confounding the identification of truly predictive markers. Future studies with longer observation periods for all cohorts may help further refine the distinction between the true prodrome and disease-resistant states.

## Conclusions

This study provides the first multifaceted, sequential characterization of the radiographic features that define the MRONJ prodrome (Stage 0) in a translationally relevant rice rat model. Our findings demonstrate a clear divergence between quantitative and qualitative radiographic assessments. While quantitative MicroCT analysis revealed significant increases in bone volume and density in response to ZOL, these changes were universal across all ZOL-treated groups. They failed to distinguish between rats that remained asymptomatic and those that progressed to clinical bone exposure. In contrast, qualitative radiographic features, particularly cortical erosion and crater-like defects, emerged as early, localized predictors of disease onset, appearing up to three weeks before the clinical manifestation of exposed bone. Furthermore, the progressive increase in the modified CRI suggests that a threshold of cumulative skeletal damage exists during the prodromal phase preceding the transition to clinical MRONJ.

By bridging preclinical modeling and clinical observations, this research underscores the importance of advanced three-dimensional imaging for the early diagnosis of MRONJ during the prodrome. Identifying these signatures during the prodromal phase offers a unique opportunity for early clinical intervention, potentially preventing the progression of debilitating bone exposure in patients at risk. Future studies should focus on correlating these radiographic markers with the underlying molecular and inflammatory drivers further to refine the diagnostic criteria for Stage 0 MRONJ

By bridging preclinical modeling and clinical observations, this research underscores the importance of advanced three-dimensional imaging for the early diagnosis of MRONJ during the prodrome. Identifying these signatures during the prodromal phase offers a unique opportunity for early clinical intervention, potentially preventing the progression of debilitating bone exposure in patients at risk. Future studies should focus on correlating these radiographic markers with the underlying molecular and inflammatory drivers further to refine the diagnostic criteria for Stage 0 MRONJ.

## Data availability statement

The raw data supporting the conclusions of this article will be made available by the authors upon request.

## Ethics Statement

The experimental protocol (202008453) was reviewed and approved by the UF Institutional Animal Care and Use Committee (IACUC).

## Author Contributions

*Conceptualization*: JIA, DBK, JFY, and AG developed the project idea and wrote the initial grant proposal.

Methodology: JIA, DBK, JFY. Designed the experimental protocols and timelines.

*Animal Husbandry*: CJCC, DGF, CMC, DKG, and JIA managed animal breeding, daily animal care, and health monitoring.

*Experimental Procedures*: CJCC, DGF, CMC, DKG, CC, JFY, DMO, and JIA conducted the *in vivo* experiments, performed all animal injections, and managed the regular dosing schedules. Sample Collection: CJCC, DGF, CMC, DKG, CC, JK, DMO, and JIA performed the necropsies and harvested the target tissues.

*Data Curation*: CJCC, DGF, CMC, DKG, BN, CC, JK, JFY, DMO, AG, DBK and JIA managed daily data recording and compiled the final dataset.

Formal Analysis: CJCC, DKG, BN, JK, JFY, DMO, AP, AG, DBK and JIA. Analyzed the raw datasets and led to the interpretation of the data.

*Writing – Original Draft*: JIA, CJCC, JFY, and DBK. Wrote the initial manuscript draft.

*Writing – Review & Editing*: JIA, CJCC, JFY, DMO, AG, JIA. All authors reviewed the manuscript draft, provided critical feedback, and approved the final version.

## Publisher’s note

All claims expressed in this article are solely those of the authors and do not necessarily represent those of their affiliated organizations or those of the publisher, the editors, and the reviewers. Any product that may be evaluated in this article or claim that its manufacturer may make is not guaranteed or endorsed by the publisher.

## Supplementary material

The Supplementary Material for this article can be found online.

## Conflict of Interest

The authors have no conflicts of interest.

## Funding

This research was supported by the National Institute of Dental and Craniofacial Research (NIDCR), R21DE031449. This work was also supported by the North Florida/South Georgia Veterans Health System, Gainesville, FL, and the Office of Research and Development, Department of Veterans Affairs (VA equipment grant #1IS1BX003118-01 to JFY).

## Abbreviations

AAALAC: Association for Assessment and Accreditation of Laboratory Animal Care
AAOMS: American Association of Oral and Maxillofacial Surgeons
ACD: Accidental cell death
ANOVA: Analysis of Variance
BCS: Body condition score
BMA: Bone-modifying agents
BMD: Bone mineral density
BV: Bone volume
BV/TV: Bone volume fraction
BW: Body weight
CBCT: Cone beam computed tomography
Conn.D: Connectivity density
CRI: Composite Radiographic Index
DAMPs: Damage-associated molecular patterns
FDR: False discovery rate
GQG: Gross Quadrant Grade
GQS: Gross Quadrant Scores
HSF: High soluble fiber diet
IACUC: Institutional Animal Care and Use Committee
M2–M3: Second and third maxillary molars
MicroCT: Micro-computed Tomography
MRONJ: Medication-Related Osteonecrosis of the Jaw
N-BPs: Nitrogen-containing bisphosphonates
PD: Periodontitis
PET/CT: Positron emission tomography/computed tomography
Po(tot): Total porosity
RANKL: Receptor Activator of Nuclear Factor kappa-B Ligand
RCD: Regulated cell death
REML: Residual maximum likelihood
ROI: Region of Interest
SD: Standard deviation
STD: Standard diet
Tb.N: Trabecular number
Tb.Sp: Trabecular separation
Tb.Th: Trabecular thickness
TMD: Tissue mineral density
TV: Total volume
VEH: Vehicle (Saline control)
ZOL: Zoledronic Acid

## Notes

### Competing Interest Statement

The authors have declared no competing interest.

## References

[1] S.L. Ruggiero, T.B. Dodson, T. Aghaloo, E.R. Carlson, B.B. Ward, D. Kademani, American Association of Oral and Maxillofacial Surgeons’ Position Paper on Medication-Related Osteonecrosis of the Jaws-2022 Update, J Oral Maxillofac Surg 80(5) (2022) 920–943.

[2] C. Van Poznak, M.R. Somerfield, W.E. Barlow, J.S. Biermann, L.D. Bosserman, M.J. Clemons, S.K. Dhesy-Thind, M.S. Dillmon, A. Eisen, E.S. Frank, R. Jagsi, R. Jimenez, R.L. Theriault, T.A. Vandenberg, G.C. Yee, B. Moy, Role of Bone-Modifying Agents in Metastatic Breast Cancer: An American Society of Clinical Oncology-Cancer Care Ontario Focused Guideline Update, J Clin Oncol 35(35) (2017) 3978–3986.

[3] M. Aapro, P.A. Abrahamsson, J.J. Body, R.E. Coleman, R. Colomer, L. Costa, L. Crino, L. Dirix, M. Gnant, J. Gralow, P. Hadji, G.N. Hortobagyi, W. Jonat, A. Lipton, A. Monnier, A.H. Paterson, R. Rizzoli, F. Saad, B. Thurlimann, Guidance on the use of bisphosphonates in solid tumours: recommendations of an international expert panel, Ann Oncol 19(3) (2008) 420–32.

[4] A.T. Stopeck, A. Lipton, J.J. Body, G.G. Steger, K. Tonkin, R.H. de Boer, M. Lichinitser, Y. Fujiwara, D.A. Yardley, M. Viniegra, M. Fan, Q. Jiang, R. Dansey, S. Jun, A. Braun, Denosumab compared with zoledronic acid for the treatment of bone metastases in patients with advanced breast cancer: a randomized, double-blind study, J. Clin. Oncol 28(35) (2010) 5132–5139.

[5] T. Van den Wyngaert, K. Wouters, M.T. Huizing, J.B. Vermorken, RANK ligand inhibition in bone metastatic cancer and risk of osteonecrosis of the jaw (ONJ): non bis in idem?, Support. Care Cancer 19(12) (2011) 2035–2040.

[6] E.W. Yu, E. Tsourdi, B.L. Clarke, D.C. Bauer, M.T. Drake, Osteoporosis Management in the Era of COVID-19, J Bone Miner Res 35(6) (2020) 1009–1013.

[7] A.A. Khan, A. Morrison, D.A. Hanley, D. Felsenberg, L.K. McCauley, F. O’Ryan, I.R. Reid, S.L. Ruggiero, A. Taguchi, S. Tetradis, N.B. Watts, M.L. Brandi, E. Peters, T. Guise, R. Eastell, A.M. Cheung, S.N. Morin, B. Masri, C. Cooper, S.L. Morgan, B. Obermayer-Pietsch, B.L. Langdahl, R. Al Dabagh, K.S. Davison, D.L. Kendler, G.K. Sandor, R.G. Josse, M. Bhandari, M. El Rabbany, D.D. Pierroz, R. Sulimani, D.P. Saunders, J.P. Brown, J. Compston, J. International Task Force on Osteonecrosis of the, Diagnosis and management of osteonecrosis of the jaw: a systematic review and international consensus, J Bone Miner Res 30(1) (2015) 3–23.

[8] S.L. Ruggiero, T.B. Dodson, J. Fantasia, R. Goodday, T. Aghaloo, B. Mehrotra, F. O’Ryan, American Association of Oral and Maxillofacial Surgeons position paper on medication-related osteonecrosis of the jaw--2014 update, J. Oral Maxillofac. Surg 72(10) (2014) 1938–1956.

[9] A. Soundia, D. Hadaya, N. Esfandi, R.S. de Molon, O. Bezouglaia, S.M. Dry, F.Q. Pirih, T. Aghaloo, S. Tetradis, Osteonecrosis of the jaws (ONJ) in mice after extraction of teeth with periradicular disease, Bone 90 (2016) 133–141.

[10] M. Song, A. Alshaikh, T. Kim, S. Kim, M. Dang, S. Mehrazarin, K.H. Shin, M. Kang, N.H. Park, R.H. Kim, Preexisting Periapical Inflammatory Condition Exacerbates Tooth Extraction-induced Bisphosphonate-related Osteonecrosis of the Jaw Lesions in Mice, J. Endod 42(11) (2016) 1641–1646.

[11] J.T. Wan, D.M. Sheeley, M.J. Somerman, J.S. Lee, Mitigating osteonecrosis of the jaw (ONJ) through preventive dental care and understanding of risk factors, Bone Res 8 (2020) 14.

[12] H. Katsarelis, N.P. Shah, D.K. Dhariwal, M. Pazianas, Infection and medication-related osteonecrosis of the jaw, J Dent Res 94(4) (2015) 534–9.

[13] T. Kikuiri, I. Kim, T. Yamaza, K. Akiyama, Q. Zhang, Y. Li, C. Chen, W. Chen, S. Wang, A.D. Le, S. Shi, Cell-based immunotherapy with mesenchymal stem cells cures bisphosphonate-related osteonecrosis of the jaw-like disease in mice, J Bone Miner. Res 25(7) (2010) 1668–1679.

[14] T. Hasegawa, S. Hayashida, E. Kondo, Y. Takeda, H. Miyamoto, Y. Kawaoka, N. Ueda, E. Iwata, H. Nakahara, M. Kobayashi, S. Soutome, S.I. Yamada, I. Tojyo, Y. Kojima, M. Umeda, S. Fujita, H. Kurita, Y. Shibuya, T. Kirita, T. Komori, M. Japanese Study Group of Co-operative Dentistry with, Medication-related osteonecrosis of the jaw after tooth extraction in cancer patients: a multicenter retrospective study, Osteoporos Int 30(1) (2019) 231–239.

[15] T.L. Aghaloo, B. Kang, E.C. Sung, M. Shoff, M. Ronconi, J.E. Gotcher, O. Bezouglaia, S.M. Dry, S. Tetradis, Periodontal disease and bisphosphonates induce osteonecrosis of the jaws in the rat, J. Bone Miner. Res 26(8) (2011) 1871–1882.

[16] J.I. Aguirre, M.P. Akhter, D.B. Kimmel, J.E. Pingel, A. Williams, M. Jorgensen, L. Kesavalu, T.J. Wronski, Oncologic doses of zoledronic acid induce osteonecrosis of the jaw-like lesions in rice rats (Oryzomys palustris) with periodontitis, J. Bone Miner. Res 27(10) (2012) 2130–2143.

[17] R.S. de Molon, S. Cheong, O. Bezouglaia, S.M. Dry, F. Pirih, J.A. Cirelli, T.L. Aghaloo, S. Tetradis, Spontaneous osteonecrosis of the jaws in the maxilla of mice on antiresorptive treatment: a novel ONJ mouse model, Bone 68 (2014) 11–9.

[18] J.G. Messer, J.M. Jiron, J.L. Mendieta Calle, E.J. Castillo, R. Israel, E.G. Phillips, J.F. Yarrow, C. Van Poznak, L. Kesavalu, D.B. Kimmel, J.I. Aguirre, Zoledronate Treatment Duration Is Linked to Bisphosphonate-Related ONJ Prevalence in Rice Rats with Generalized Periodontitis, Oral Dis 25(4) (2019) 1116–1135.

[19] J.G. Messer, J.L. Mendieta Calle, J.M. Jiron, E.J. Castillo, C. Van Poznak, N. Bhattacharyya, D.B. Kimmel, J.I. Aguirre, Zoledronic acid increases the prevalence of medication-related osteonecrosis of the jaw in a dose dependent manner in rice rats (Oryzomys palustris) with localized periodontitis, Bone 108 (2018) 79–88.

[20] S. Fedele, S.R. Porter, F. D’Aiuto, S. Aljohani, P. Vescovi, M. Manfredi, P.G. Arduino, R. Broccoletti, A. Musciotto, O. Di Fede, T.S. Lazarovici, G. Campisi, N. Yarom, Nonexposed variant of bisphosphonate-associated osteonecrosis of the jaw: a case series, Am J Med 123(11) (2010) 1060–4.

[21] A. Soundia, D. Hadaya, S.M. Mallya, T.L. Aghaloo, S. Tetradis, Radiographic predictors of bone exposure in patients with stage 0 medication-related osteonecrosis of the jaws, Oral Surg Oral Med Oral Pathol Oral Radiol 126(6) (2018) 537–544.

[22] J.G. Messer, E.J. Castillo, A.M. Abraham, J.M. Jiron, R. Israel, J.F. Yarrow, S. Thomas, M.C. Reynolds, R.D. Wnek, M. Jorgensen, N. Wanionok, C. Van Poznak, I. Bhattacharyya, D.B. Kimmel, J.I. Aguirre, Anti-vascular endothelial growth factor antibody monotherapy causes destructive advanced periodontitis in rice rats (Oryzomys palustris), Bone 130 (2020) 115141.

[23] E.J. Castillo, J.M. Jiron, C.S. Croft, D.G. Freehill, C.M. Castillo, J. Kura, J.F. Yarrow, I. Bhattacharyya, D.B. Kimmel, J.I. Aguirre, Intermittent parathyroid hormone enhances the healing of medication-related osteonecrosis of the jaw lesions in rice rats, Front Med (Lausanne) 10 (2023) 1179350.

[24] J.I. Aguirre, E.J. Castillo, D.B. Kimmel, Preclinical models of medication-related osteonecrosis of the jaw (MRONJ), Bone 153 (2021) 116184.

[25] E.J. Castillo, J.G. Messer, A.M. Abraham, J.M. Jiron, A.V. Alekseyenko, R. Israel, S. Thomas, G.M. Gonzalez-Perez, S. Croft, A. Gohel, N. Bhattacharyya, J.F. Yarrow, C.M. Novince, D.B. Kimmel, J.I. Aguirre, Preventing or Controlling Periodontitis Reduces the Occurrence of Osteonecrosis of the Jaw (ONJ) in Rice Rats (Oryzomys palustris), Bone (2021) 115866.

[26] J.I. Aguirre, K. Edmonds, B. Zamora, J. Pingel, L. Thomas, D. Cancel, L. Schneider, M.K. Reinhard, A.H. Battles, M.P. Akhter, D.B. Kimmel, T.J. Wronski, Breeding, Husbandry, Veterinary Care, and Hematology of Marsh Rice Rats (Oryzomys palustris), a Small Animal Model for Periodontitis, J. Am. Assoc. Lab Anim Sci 54(1) (2015) 51–58.

[27] J.G. Messer, J.M. Jiron, H.Y. Chen, E.J. Castillo, J.L. Mendieta Calle, M.K. Reinhard, D.B. Kimmel, J.I. Aguirre, Prevalence of Food Impaction-Induced Periodontitis in Conventionally Housed Marsh Rice Rats (Oryzomys palustris), Comp Med 67(1) (2017) 43–50.

[28] E. Castillo, A. Abraham, S. Croft, G. Gonzalez-Perez, J. Jiron, S. Thomas, I. Bhattacharyya, D. Kimmel, J.I. Aguirre, The Role of Pre-existing Infection/Inflammation and Oncology Doses of Zoledronic Add in the Development of Osteonecrosis of the jaw after Tooth Extraction in Rice Rats, JOURNAL OF BONE AND MINERAL RESEARCH, WILEY 111 RIVER ST, HOBOKEN 07030-5774, NJ USA, 2020, pp. 280–280.

[29] J.G. Messer, S. La, D.E. Kipp, E.J. Castillo, J.F. Yarrow, M. Jorgensen, R.D. Wnek, D.B. Kimmel, J.I. Aguirre, Diet-induced Generalized Periodontitis in Lewis Rats, Comp Med 69(5) (2019) 384–400.

[30] M. Bouxsein, S.K. Boyd, B.A. Christiansen, R. Guldberg, K.J. Jepsen, R. Muller, Guidelines for Assessment of Bone Microstructure in Rodents Using Micro-Computed Tomogrraphy, J Bone Miner. Res 25(7) (2010) 1468–1486.

[31] J.F. Yarrow, R.D. Wnek, C.F. Conover, M.C. Reynolds, K.H. Buckley, J.R. Kura, T.W. Sutor, D.M. Otzel, A.J. Mattingly, S. Croft, J.I. Aguirre, S.E. Borst, D.T. Beck, D.J. McCullough, Bone loss after severe spinal cord injury coincides with reduced bone formation and precedes bone blood flow deficits, J Appl Physiol (1985) 131(4) (2021) 1288–1299.

[32] J.F. Yarrow, R.D. Wnek, C.F. Conover, M.C. Reynolds, K.H. Buckley, J.R. Kura, T.W. Sutor, D.M. Otzel, A.J. Mattingly, S.E. Borst, S.M. Croft, J.I. Aguirre, D.T. Beck, D.J. McCullough, Passive Cycle Training Promotes Bone Recovery after Spinal Cord Injury without Altering Resting-State Bone Perfusion, Med Sci Sports Exerc 55(5) (2023) 813–823.

[33] J.R. Kura, B. Cheung, C.F. Conover, R.D. Wnek, M.C. Reynolds, K.H. Buckley, B.M. Soto, D.M. Otzel, J.I. Aguirre, J.F. Yarrow, Passive bicycle training stimulates epiphyseal bone formation and restores bone integrity independent of locomotor recovery in a rat spinal cord injury model, J Appl Physiol (1985) 137(3) (2024) 676–688.

[34] J. Aguirre, J. Pingel, X. Xia, A. Williams, K. Edmonds, M. Rivera, M. Reinhard, A. Battles, D. Kimmel, L. Kesavalu, The Rice Rat (Oryzomys palustris) Model for Periodontal Disease: Characterization of the Lesions and Technical Features of the Model, JOURNAL OF THE AMERICAN ASSOCIATION FOR LABORATORY ANIMAL SCIENCE, AMER ASSOC LABORATORY ANIMAL SCIENCE 9190 CRESTWYN HILLS DR, MEMPHIS, TN …, 2010, pp. 681–681.

[35] J.I. Aguirre, M. Akhter, D. Kimmel, J. Pingel, X. Xia, A. Williams, M. Jorgensen, K. Edmonds, J. Lee, M. Reinhard, A. Battles, L. Kesavalu, T.J. Wronski, Enhanced alveolar bone loss in a model of non-invasive periodontitis in rice rats, Oral Dis 18(5) (2012) 459–468.

[36] E. Franco-Pretto, M. Pacheco, A. Moreno, O. Messa, J. Gnecco, Bisphosphonate-induced osteonecrosis of the jaws: clinical, imaging, and histopathology findings, Oral Surg Oral Med Oral Pathol Oral Radiol 118(4) (2014) 408–17.

[37] L.Z. Zheng, J.L. Wang, L. Kong, L. Huang, L. Tian, Q.Q. Pang, X.L. Wang, L. Qin, Steroid-associated osteonecrosis animal model in rats, J Orthop Translat 13 (2018) 13–24.

[38] L. Yang, K. Boyd, S.C. Kaste, L. Kamdem Kamdem, R.J. Rahija, M.V. Relling, A mouse model for glucocorticoid-induced osteonecrosis: effect of a steroid holiday, J Orthop Res 27(2) (2009) 169–75.

[39] S. Kuroshima, J. Yamashita, Chemotherapeutic and antiresorptive combination therapy suppressed lymphangiogenesis and induced osteonecrosis of the jaw-like lesions in mice, Bone 56(1) (2013) 101–109.

[40] J. Yamashita, K. Koi, D.Y. Yang, L.K. McCauley, Effect of zoledronate on oral wound healing in rats, Clin. Cancer Res 17(6) (2011) 1405–1414.

[41] C.J.F. Cruz, D.G.; Castillo, C.M.; Chavez, N.A.; Conover, C.; Kura, J. Yarrow, J.F.; Castillo, E.J.; Powers, A.; Gohel, A.; Bhattacharyya, I.; Kimmel, D.B.; Aguirre, J. I., In-Vivo Sequential MicroCT-based Radiographic Features of the Pre-clinical ONJ Prodrome, Journal of Bone and Mineral Research 2024, WILEY 111 RIVER ST, HOBOKEN 07030-5774, NJ USA., Toronto, Canada, 2024.

[42] P. Rugani, C. Walter, B. Kirnbauer, S. Acham, Y. Begus-Nahrman, N. Jakse, Prevalence of Medication-Related Osteonecrosis of the Jaw in Patients with Breast Cancer, Prostate Cancer, and Multiple Myeloma, Dent J (Basel) 4(4) (2016).

[43] R.E. Coleman, M. Collinson, W. Gregory, H. Marshall, R. Bell, D. Dodwell, M. Keane, M. Gil, P. Barrett-Lee, D. Ritchie, A. Bowman, V. Liversedge, R.H. De Boer, J.L. Passos-Coelho, S. O’Reilly, G. Bertelli, J. Joffe, J.E. Brown, C. Wilson, J.C. Tercero, J. Jean-Mairet, R. Gomis, D. Cameron, Benefits and risks of adjuvant treatment with zoledronic acid in stage II/III breast cancer. 10 years follow-up of the AZURE randomized clinical trial (BIG 01/04), J Bone Oncol 13 (2018) 123–135.

[44] C.H. Van Poznak, J.M. Unger, A.K. Darke, C. Moinpour, R.A. Bagramian, M.M. Schubert, L.K. Hansen, J.D. Floyd, S.R. Dakhil, D.L. Lew, J.L. Wade, 3rd, M.J. Fisch, N.L. Henry, D.L. Hershman, J. Gralow, Association of Osteonecrosis of the Jaw With Zoledronic Acid Treatment for Bone Metastases in Patients With Cancer, JAMA Oncol 7(2) (2021) 246–254.

[45] C. Brunner, M. Arvandi, C. Marth, D. Egle, F. Baumgart, M. Emmelheinz, B. Walch, J. Lercher, C. Iannetti, E. Woll, A. Pechlaner, A. Zabernigg, B. Volgger, M. Castellan, O.T. Andraschofsky, A. Markl, M. Hubalek, M. Schnallinger, S. Puntscher, U. Siebert, S. Schonherr, L. Forer, E. Bruckmoser, J. Laimer, Incidence of Medication-Related Osteonecrosis of the Jaw in Patients With Breast Cancer During a 20-Year Follow-Up: A Population-Based Multicenter Retrospective Study, J Clin Oncol 43(2) (2025) 180–188.

[46] J. Everts-Graber, D. Lehmann, J.P. Burkard, B. Schaller, B. Gahl, H. Hauselmann, U. Studer, H.R. Ziswiler, S. Reichenbach, T. Lehmann, Risk of Osteonecrosis of the Jaw Under Denosumab Compared to Bisphosphonates in Patients With Osteoporosis, J Bone Miner Res 37(2) (2022) 340–348.

[47] H.G. Bone, R.B. Wagman, M.L. Brandi, J.P. Brown, R. Chapurlat, S.R. Cummings, E. Czerwinski, A. Fahrleitner-Pammer, D.L. Kendler, K. Lippuner, J.Y. Reginster, C. Roux, J. Malouf, M.N. Bradley, N.S. Daizadeh, A. Wang, P. Dakin, N. Pannacciulli, D.W. Dempster, S. Papapoulos, 10 years of denosumab treatment in postmenopausal women with osteoporosis: results from the phase 3 randomised FREEDOM trial and open-label extension, Lancet Diabetes Endocrinol 5(7) (2017) 513–523.

[48] J.F. Huang, J. Shen, X. Li, R. Rengan, N. Silvestris, M. Wang, L. Derosa, X. Zheng, A. Belli, X.L. Zhang, Y.M. Li, A. Wu, Incidence of patients with bone metastases at diagnosis of solid tumors in adults: a large population-based study, Ann Transl Med 8(7) (2020) 482.

[49] Z. Hu, S. Yang, Z. Xu, X. Zhang, H. Wang, G. Fan, X. Liao, Prevalence and risk factors of bone metastasis and the development of bone metastatic prognostic classification system: a pan-cancer population study, Aging (Albany NY) 15(22) (2023) 13134–13149.

[50] J.A. Kanis, Assessment of osteoporosis at the primary health-care level. Technical Report, World Health Organization Collaborating Centre for Metabolic Bone Diseases, University of Sheffield, Sheffield, UK, 2007.

[51] S.L. Ruggiero, T.B. Dodson, L.A. Assael, R. Landesberg, R.E. Marx, B. Mehrotra, O. American Association of, S. Maxillofacial, American Association of Oral and Maxillofacial Surgeons position paper on bisphosphonate-related osteonecrosis of the jaws--2009 update, J Oral Maxillofac Surg 67(5 Suppl) (2009) 2–12.

[52] A. Bedogni, V. Fusco, A. Agrillo, G. Campisi, Learning from experience. Proposal of a refined definition and staging system for bisphosphonate-related osteonecrosis of the jaw (BRONJ), Oral Dis 18(6) (2012) 621–3.

[53] R. Kunchur, A. Need, T. Hughes, A. Goss, Clinical investigation of C-terminal cross-linking telopeptide test in prevention and management of bisphosphonate-associated osteonecrosis of the jaws, J Oral Maxillofac Surg 67(6) (2009) 1167–73.

[54] K.E. Fleisher, G. Welch, S. Kottal, R.G. Craig, D. Saxena, R.S. Glickman, Predicting risk for bisphosphonate-related osteonecrosis of the jaws: CTX versus radiographic markers, Oral Surg Oral Med Oral Pathol Oral Radiol Endod 110(4) (2010) 509–16.

[55] M. Schiodt, J. Reibel, P. Oturai, T. Kofod, Comparison of nonexposed and exposed bisphosphonate-induced osteonecrosis of the jaws: a retrospective analysis from the Copenhagen cohort and a proposal for an updated classification system, Oral Surg Oral Med Oral Pathol Oral Radiol 117(2) (2014) 204–13.

[56] N.B. Watts, Bisphosphonate treatment of osteoporosis, Clin Geriatr Med 19(2) (2003) 395–414.

[57] F.S. O’Ryan, S. Khoury, W. Liao, M.M. Han, R.L. Hui, D. Baer, D. Martin, D. Liberty, J.C. Lo, Intravenous bisphosphonate-related osteonecrosis of the jaw: bone scintigraphy as an early indicator, J. Oral Maxillofac. Surg 67(7) (2009) 1363–1372.

[58] E.R. Carlson, J.D. Basile, The role of surgical resection in the management of bisphosphonate-related osteonecrosis of the jaws, J Oral Maxillofac Surg 67(5 Suppl) (2009) 85–95.

[59] P.D. Delmas, The use of bisphosphonates in the treatment of osteoporosis, Curr Opin Rheumatol 17(4) (2005) 462–6.

[60] E. Eleutherakis-Papaiakovou, A. Bamias, Antiresorptive treatment-associated ONJ, Euro. J. Cancer Care 20 (2017) 8–24.

[61] E.R. Carlson, B.J. Schlott, Anti-resorptive osteonecrosis of the jaws: facts forgotten, questions answered, lessons learned, Oral. Maxillofac. Surg. Clin. North Am 26(2) (2014) 171–191.

[62] R.E. Marx, Pamidronate (Aredia) and zoledronate (Zometa) induced avascular necrosis of the jaws: a growing epidemic, J Oral Maxillofac. Surg 61(9) (2003) 1115–1117.

[63] J.P. Bilezikian, Osteonecrosis of the jaw--do bisphosphonates pose a risk?, N. Engl. J Med 355(22) (2006) 2278–2281.

[64] R.E. Marx, Y. Sawatari, M. Fortin, V. Broumand, Bisphosphonate-induced exposed bone (osteonecrosis/osteopetrosis) of the jaws: risk factors, recognition, prevention, and treatment, J Oral Maxillofac. Surg 63(11) (2005) 1567–1575.

[65] C.L. Li, W.W. Lu, C.J. Seneviratne, W.K. Leung, R.A. Zwahlen, L.W. Zheng, Role of periodontal disease in bisphosphonate-related osteonecrosis of the jaws in ovariectomized rats, Clin. Oral Implants. Res 27(1) (2016) 1–6.

[66] S.L. Ruggiero, Guidelines for the diagnosis of bisphosphonate-related osteonecrosis of the jaw (BRONJ), Clin Cases Miner Bone Metab 4(1) (2007) 37–42.

[67] M.E. Steinberg, G.D. Hayken, D.R. Steinberg, A quantitative system for staging avascular necrosis, J Bone Joint Surg Br 77(1) (1995) 34–41.

